# *Bombyx mori* builds holocentric centromeres every cell cycle

**DOI:** 10.64898/2026.12.22.776031

**Authors:** Pablo Leiva, Gaetan Cornilleau, Ines A. Drinnenberg

## Abstract

Although centromeres are essential for accurate chromosome segregation in all organisms, eukaryotes have evolved remarkably different solutions for specifying these chromosomal regions. In monocentric organisms, CENP-A chromatin maintains a single centromere at a fixed chromosomal locus across cell divisions through self-propagating epigenetic inheritance. In contrast, holocentric chromosomes lack a single localized centromere, with centromeric activity distributed along their length. Lepidoptera represent a striking example of this alternative architecture and have, remarkably, lost CENP-A and other canonical centromere components. This raises the question of whether centromere identity is specified and propagated in the absence of a constitutive centromere mark. Using genomic profiling in the silkmoth *Bombyx mori*, we demonstrate that centromere domains are dynamic and vary between cell lines concurrent with differences in gene expression. The inner kinetochore network (CCAN) is not constitutively bound to chromatin but assembles during G2 and disassembles after mitosis. This is in stark contrast with the persistent kinetochore architecture characteristic of monocentric species. We identify transcriptional regulation of CENP-T as an important determinant of centromere profiles in *B. mori* and show that *Caenorhabditis elegans* CENP-A expressed from the endogenous CENP-T promoter is correctly incorporated at *B. mori* centromeres. Our findings argue that centromere identity in Lepidoptera is re-established from permissive chromatin during each cell cycle rather than maintained epigenetically. These results reveal an unexpected plasticity in the mechanisms that define centromere identity, from epigenetically maintained monocentric centromeres to dynamically re-established holocentric centromeres.

## Introduction

Centromeres are essential chromosomal loci where kinetochores assemble. These large protein complexes mediate spindle microtubule attachment and ensure the accurate transmission of chromosomes during cell division. Although all eukaryotes rely on this fundamental process, the molecular and spatial solutions to achieve faithful chromosome segregation vary remarkably. This diversity is particularly striking at centromeres, where genomic organization, molecular composition, and regulatory mechanisms diverge considerably across species. Paradoxically, despite their universal function, centromeres are among the most rapidly evolving regions of eukaryotic genomes ^1–7^.

In most eukaryotes, centromeres localize to a single region on each chromosome, typically spanning megabase-scale arrays enriched in satellite DNA and/or transposable elements ^4–6,8–12^. Importantly, centromere position is epigenetically defined rather than primarily determined by DNA sequence, allowing stable inheritance at a fixed chromosomal location across cell divisions. The histone H3 variant CENP-A marks centromeric chromatin and confers positional memory ^13–15^. One prerequisite is the stability of CENP-A nucleosomes, which have very low turnover rates and are efficiently recycled during DNA replication ^16–24^. Nevertheless, replication dilutes the density of CENP-A nucleosomes, and their replenishment in early G1 is essential to maintain centromere identity. In humans, pre-existing CENP-A nucleosomes template the deposition of new CENP-A through a tightly regulated deposition pathway ^16,25–29^. This self-reinforcing epigenetic feedback loop maintains centromere identity and position across cell divisions, preventing ectopic centromere formation and safeguarding genome stability.

Kinetochores are large bi-partite protein assemblies that interact with CENP-A marked chromatin and mediate the interaction between chromosomes and spindle microtubules. The inner kinetochore complex, also known as the Constitutive Centromere-Associated Network (CCAN), is recruited to centromeric chromatin through direct recognition of CENP-A nucleosomes via CENP-N and CENP-C, with CENP-C serving as the main scaffolding component ^30–36^. Recent structural analyses showed that the human CCAN forms the load-bearing core of the inner kinetochore and primarily engages centromeric chromatin through interactions with linker DNA between nucleosomes ^37–39^. As its name suggests, the CCAN remains constitutively associated with centromeric chromatin throughout the cell cycle ^34–36,40^. In contrast, the outer kinetochore, also referred to as KMN (Knl1–Mis12–Ndc80) network, assembles onto CCAN in a cell-cycle regulated manner and forms the primary microtubule-binding interface during mitosis ^41–43^.

Despite the prevalence of monocentric chromosomal organizations described above, alternative solutions to centromere organization and chromosome segregation have evolved across eukaryotes. In several lineages, centromeric activity is not restricted to a single chromosomal locus but distributed along the entire chromosome length, resulting in holocentric chromosomes. This organization enables the formation of kinetochore–microtubule attachment sites to form across the chromosome. Notably, such mechanisms has evolved independently and repeatedly during eukaryotic evolution ^44^.

Holocentric chromosomes are found across multiple animal and plant lineages, with the nematode *Caenorhabditis elegans* and the silkworm *Bombyx mori* representing two well-characterized examples. In *C. elegans*, centromeres can form along the entire length of the chromosomes, with CENP-A^HCP-3^ distributed in broad domains that are largely anticorrelated with transcriptionally active regions ^45,46^. Unlike its role in monocentric organisms discussed above, CENP-A^HCP-3^ undergoes complete turnover during the cell cycle, is absent from the male germ line and absent from pachytene to diplotene in the female germline, challenging the notion that it serves as the stable epigenetic mark of centromere identity in this species ^45^. A similar principle governs centromere organization in *B. mori*, where centromeric domains are also distributed along chromosomes and preferentially occupy gene-poor, transcriptionally inactive regions. Notably, treating a *B. mori* derived cell line with the insect hormone ecdysone will cause the activation of a small set of hormone sensitive genes. Upregulation of these genes results in the eviction of the CCAN component CENP-T from these associated genomic regions. The removal of the hormone from the growth media results in the reestablishment of centromeric domains upon transcriptional silencing ^47^. These findings have led to a model in which centromere identity is not maintained through long-term positional memory but emerges within permissive chromosomal regions, shaped by the underlying transcriptional landscape ^47^. Intriguingly, *B. mori* and other Lepidopteran insects have lost CENP-A and its direct binding partner CENP-C, contrasting sharply with *C. elegans* and most other eukaryotes ^48^. Despite lacking these canonical centromere-specifying factors, Lepidoptera have retained a CCAN that is largely conserved in composition and architecture ^49,50^,. Recent structural studies further revealed that the lepidopteran CCAN, like its human counterpart, forms a DNA-encircling complex that engages linker DNA between nucleosomes ^37,51^. Thus, the load-bearing function that has been described for the human CCAN is conserved in the lepidopteran complex.

These observations raise fundamental questions regarding the establishment and maintenance of centromeres in *B. mori*. The remodeling of centromeric domains in response to transcriptional activation suggests that centromere profiles are dynamic and may vary across tissues and cellular states. If centromere and kinetochore assembly occur without a stable positional memory, this raises the question of whether centromere-associated factors, including CCAN components, are constitutively maintained on chromatin or exhibit cell cycle-dependent occupancy. Here, we show that centromeric domains in *B. mori* vary between cell lines with differences in gene expression, and that the CCAN is not constitutively bound to chromatin but assembles during G2 and disassembles from chromatin after mitosis. We further show that promoter activity driving the CCAN component CENP-T plays an important role in shaping centromere patterns. When expressed from this promoter, even the heterologous *C. elegans* CENP-A^HCP-3^ is targeted to endogenous centromeric domains. Our results suggest that lepidopteran centromeres are re-established in each cell cycle rather than inherited epigenetically.

## Results

### Centromere positions vary across different *B. mori* derived cell lines

We previously demonstrated that induction of a small set of genes in the *B. mori* ovary-derived cell line BmN4 causes local loss of the inner kinetochore protein CENP-T over activated gene bodies, suggesting that kinetochore positioning is constrained by the transcriptional landscape and that centromere profiles may differ between cell types with distinct gene expression programs. To test this hypothesis, we generated genome-wide profiles of CENP-T, the chromatin marks H3K27me3 and H3K36me3, and gene expression in four additional *B. mori*-derived cell lines. Specifically, we analyzed the larval fat body-derived cell line Aff3 and the three embryo-derived lines Oyanagi, pndw and M1^52–55^. Despite their distinct tissue and developmental origins, all cell lines displayed broadly similar global kinetochore organization. Approximately 50% of the genome showed CENP-T enrichment in log2 ChIP-seq signal for each cell line, indicating that a comparable fraction of the genome is permissive for kinetochore formation (Figure 1A). Consistent with our previous observations in BmN4 cells, CENP-T is enriched in regions marked by the repressive histone modification H3K27me3 and depleted from actively transcribed genes marked by H3K36me3 (Figure 1B and Figure S1A). Although CENP-T profiles were highly correlated across cell lines (Figure S1B), we identified several regions of cell line-specific CENP-T gains or losses relative to BmN4 cells (Figure 1C and D). These differences were associated with variation in gene expression. For example, we observed that CENP-T in the Aff3 cell line was depleted over genes that are expressed in Aff3 but not in BmN4 while it was enriched over genes that are not expressed in Aff3 but expressed in BmN4. This trend was consistent across all four comparisons (Figure 1E), linking cell line-specific kinetochore variation to differences in transcriptional activity.

**Figure 1.**
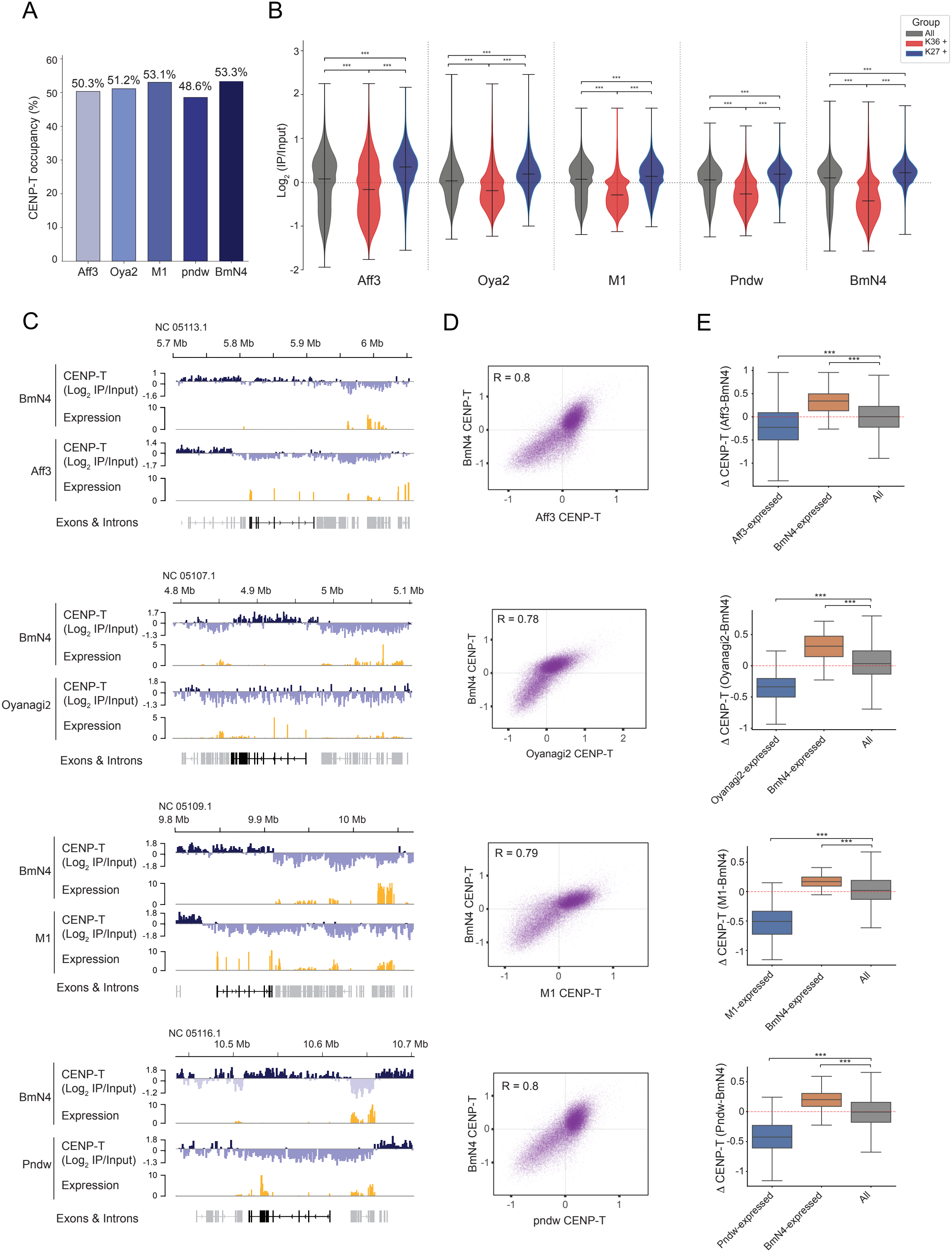
Centromeric sites in *B. mori* differ between cell lines as a consequence the differences in their gene expression profile. **(A)** Genome-wide CENP-T coverage as measured by as a fraction of 10 kb windows with positive log_2_(IP/Input) over all 10 kb windows **(B)** Violin plots depicting log_2_(IP/Input) ratio of CENP-T ChIP-Seq across all 10 kb windows (All), or windows enriched for H3K36me3 and H3K27me3 marks. Statistical significance was assessed using a two-sided Mann-Whitney U test comparing each group to the genome-wide background. **(C)** Representative chromosomal regions comparing BmN4 with the respective cell lines Aff3, Oyanagi2, M1, and Pndw. Shown are log_2_(IP/Input) of CENP-T ChIP-Seq in 1 kb windows, illustrating centromeric sites, alongside mRNA-seq (TPM) in 1 kb windows and annotated genes **(D)** Genome-wide correlation plots comparing CENP-T occupancy between BmN4 and each of the cell lines Aff3, Oyanagi2, M1, and Pndw in 10 kb windows. Pearson correlation coefficients (R) are indicated. **(E)** Boxplot: difference in CENP-T occupancy across all genes and across the subset of genes expressed in the respective cell line (Aff3, Oyanagi2, M1, and Pndw) or in BmN4 cells. Statistical significance was assessed using a two-sided Mann-Whitney U test comparing each group to the genome-wide background

### CCAN is not constitutively associated with chromatin throughout the *B. mori* cell cycle

The apparent lack of a stable positional memory for centromere formation in *B. mori* raises the question of whether kinetochore components persist on chromatin, as in vertebrate, or exhibit cell cycle-dependent assembly dynamics. To address this question, we used custom antibodies against multiple *B. mori* CCAN components (CENP-T, CENP-HIKM, CENP-OP and the newly identified CS module) and outer kinetochore complexes (Spc24/25 and Dsn1) (Figure 2A). We used immunofluorescence microscopy (IF) to quantify the fluorescence intensity on chromatin during defined stages of mitosis and interphase in BmN4 cells. All components show robust signal during all stages of mitosis with a gradual decline towards telophase (Figure 2B and Figure S2A-F). This indicates that kinetochore components are stably associated with chromatin during mitosis, with progressive disassembly as cells exit division. Given the lack of suitable markers that specifically label G1 and G2 phases in the *B. mori* derived cell line, we investigated kinetochore levels during interphase by sorting live cells based on DNA content. Spc24/25 and Dsn1 immuno-signals were undetectable during G1 and G2, supporting the notion that these complexes are only recruited to chromatin upon the onset to mitosis. Interestingly, none of the CCAN components displayed detectable immunofluorescence signals in G1 either, suggesting that, unlike in vertebrates ^15,56,57^, G1 chromatin in *B. mori* is devoid of assembled kinetochores. In contrast, G2 nuclei showed robust signals of CENP-T, CENP-HIKM and CS but not CENP-OP (Figure 2C-H). The G2 signals persisted even after triton-mediated chromatin extraction, indicating that CCAN is stably associated with chromatin (Figure S2G). These observations align with previous findings that define an assembly hierarchy for *B. mori* CCAN components, positioning CENP-OP downstream of all known *B. mori* CCAN components and the CS complex.

**Figure 2.**
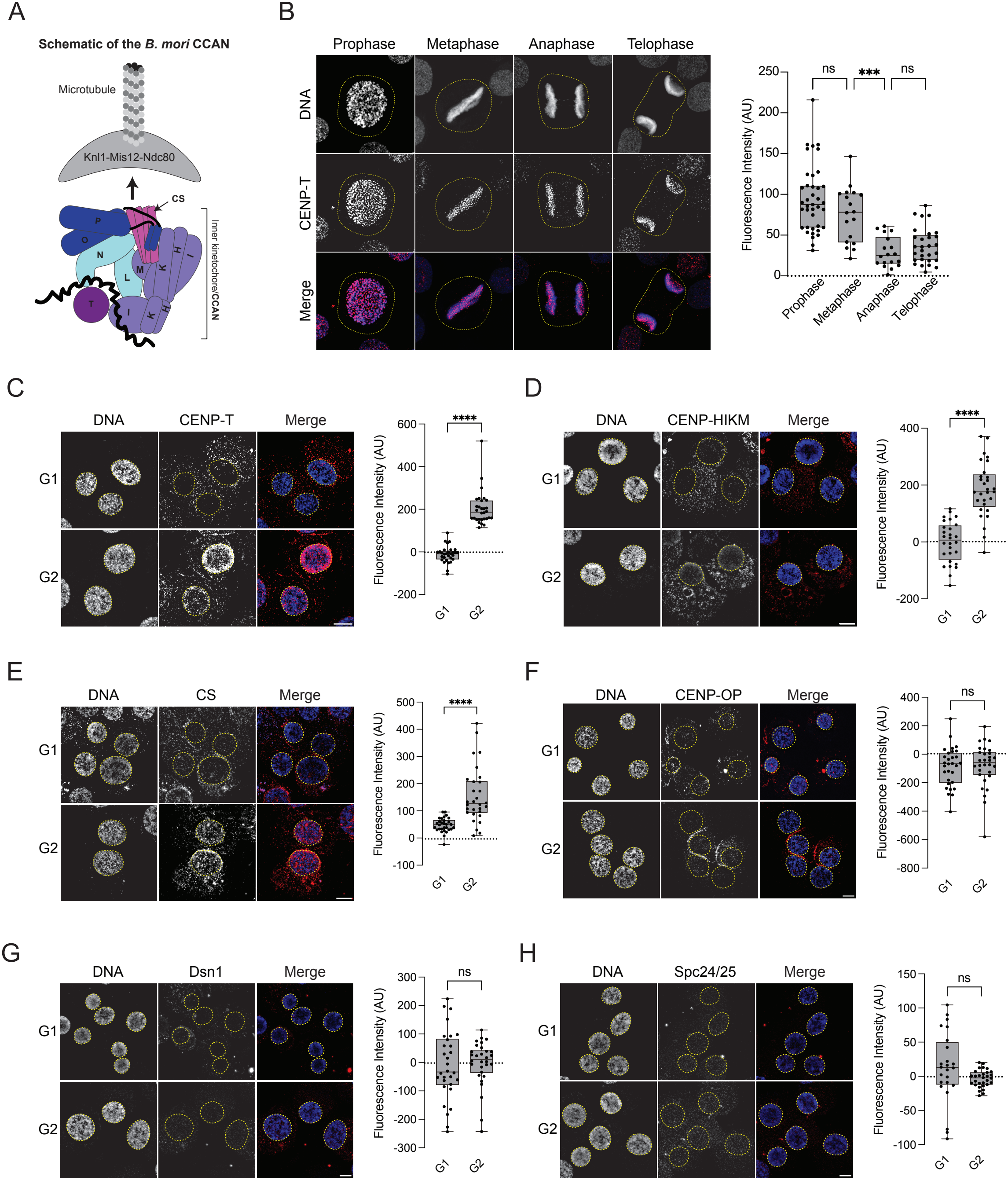
CCAN is not constitutively associated with chromatin through the *B. mori* cell cycle. **(A)** Schematic of the *B. mori* kinetochore complex (Dsn1 and Spc24/25 are part of the Mis12 and Ndc80 complex, respectively). **(B)** Representative immunofluorescence images of mitotic *B. mori* chromosomes at four stages (prophase, metaphase, anaphase, telophase) stained for DAPI and immunostained for CENP-T, with merged images shown at bottom (DAPI -blue; CENP-T antibody signal -red). Scale bar, 10 μm. Right, box plots of quantified immunofluorescence signal intensity for each protein across the four mitotic stages. Statistical significance was assessed by ordinary one-way ANOVA (α = 0.05) **(C–H)** Representative immunofluorescence images of interphase (G1 and G2) nuclei stained for DAPI and immunostained for (C) CENP-T, (D) CENP-HIKM, (E) CS, (F) CENP-OP, (G) Dsn1, and (H) Spc24/25 with merged images shown at bottom (DAPI, blue; antibody signal, red). Scale bar, 10 μm. Right, quantification of immunofluorescence signal intensity for each protein across interphase (G1 and G2). Statistical significance was assessed by unpaired t-test (α = 0.05)

Overall, this dynamic profile indicates that the *B. mori* CCAN is completely disassembled upon exit from mitosis, with no detectable chromatin association during the G1 phase of the cell cycle. This behavior contrasts sharply with vertebrate models where CCAN components are stably maintained at centromeres throughout the cell cycle.

### Centromere Architecture Emerges Through G2-Phase CCAN Accumulation

The absence of CCAN immunosignal in G1 together with the pronounced chromatin accumulation of some CCAN components in G2 raises the possibility that the formation of centromere domains may already occur during S phase. Our study showed that centromere domains in *B. mori* are anticorrelated with active histone marks and transcription (Figure 1B and Figure S1A). Since, in other organisms, euchromatin replicates early during S phase while heterochromatin typically replicates late ^58,59^, we hypothesize that *B. mori* centromere formation may be linked to late-replicating genomic domains. To test this idea, we generated genome-wide replication timing profiles using Repli-seq ^60^(Figure S3A and B) and compared them with centromeric domains defined by CENP-T ChIP-seq.

We observed a moderate negative correlation between CENP-T enrichment and replication timing (Figure 3A and S3C). To investigate further, we stratified centromeric regions into Type A (CENP-T–enriched, early replicating) and Type B (CENP-T–enriched, late replicating). Type B domains form broader, widely distributed regions, while Type A domains are more compact yet dispersed across the genome (Figure 3A). Notably, Type A domains comprised approximately 14.5% of the genome, indicating that although centromeric domains are generally biased toward late replication, early-replicating centromeric sites are also common (Figure 3B). Therefore, replication timing alone does not appear to be the primary determinant of centromere localization.

**Figure 3.**
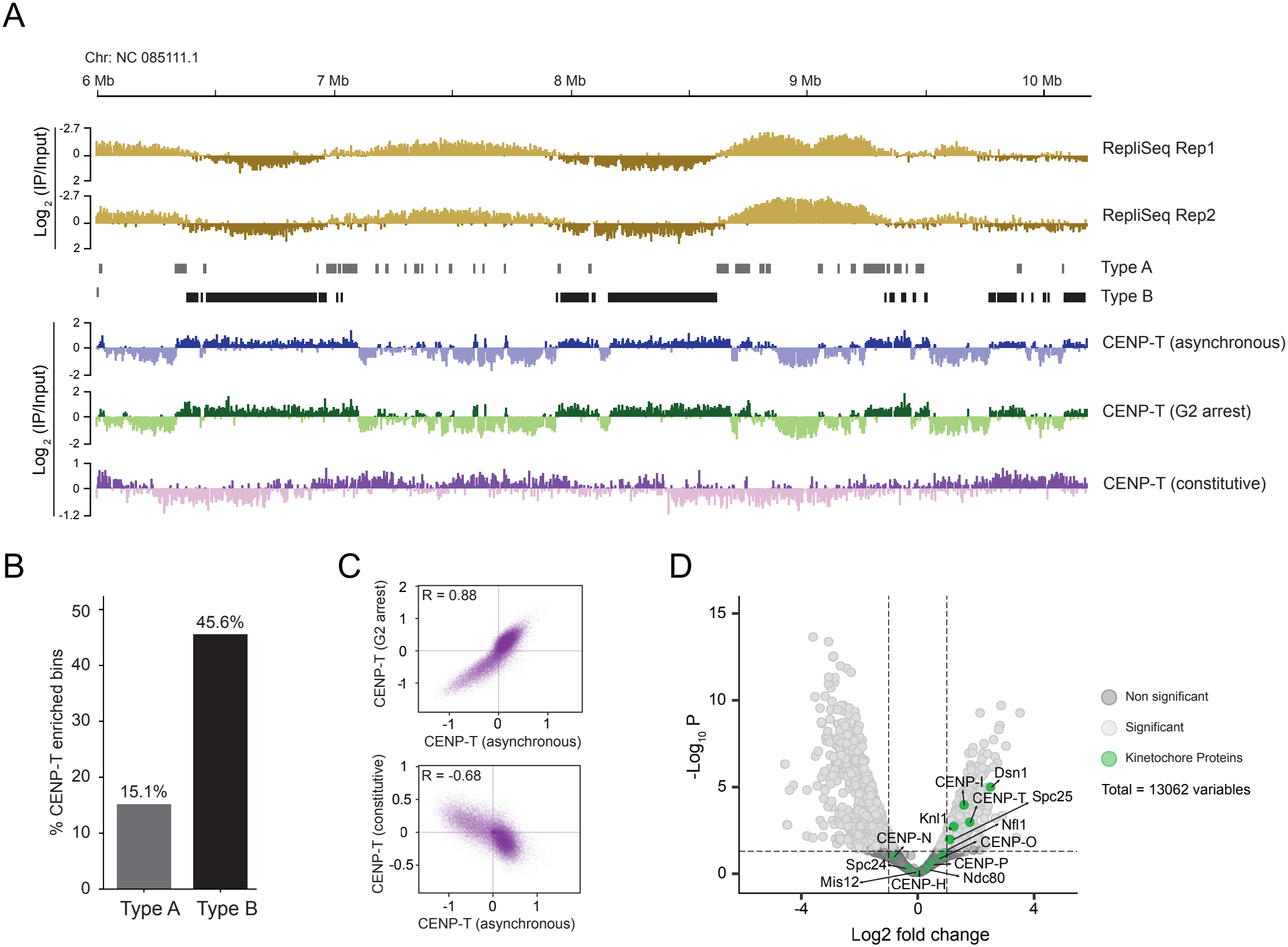
Centromere architecture emerges through G2-phase CCAN accumulation. **(A)** Representative 4 Mb genomic window of *B. mori* chromosome NC_085111.1 showing: Repli-seq tracks depicting early (positive) and late (negative) replicating regions, Type A (CENP-T enriched early replicating) and Type B (CENP-T enriched late replicating) genomic regions and enrichment tracks for endogenous CENP-T, endogenous CENP-T in G2-arrested cells and ectopically overexpressed FLAG-tagged CENP-T (OplE2prom::3xFLAG-CENP-T) indicated as constitutive. All ChIP-seq tracks represent the average log_2_(IP/Input) ratio across the genome in 1 kb windows. **(B)** Bar plot showing the percentage of total genomic bins classified as Type A versus Type B regions. **(C)** Genome-wide correlation plot comparing CENP-T occupancy in asynchronous and G2-arrested cells or cells with ectopically overexpressed CENP-T (OplE2prom::3xFLAG-CENP-T) in genome-wide 10 kb bins. Pearson correlation coefficients (R) are indicated. **(D)** Volcano plot display of differential gene expression between G1 and G2 phases. The y-axis shows −log10 of the adjusted p-value, and the x-axis shows log2 fold change. Dotted horizontal and vertical lines mark the statistical significance threshold (adjusted p-value < 0.1) and foldchange cutoff (| log2 FC| > 1.15), respectively. Highlighted in green are significantly upregulated genes, including kinetochore components such as CENP-T, Dsn1, Spc25, CENP-O and CENP-I.

To test whether CCAN components accumulate during G2, we profiled CENP-T in Cdk1 depleted cells, which arrest in late G2. CENP-T ChIP-seq profiles from these cells correlated strongly with profiles obtained from asynchronous cell populations (Figure 3A and C). Additionally, equal numbers of G2-arrested cells yielded higher levels of CENP-T-associated DNA than asynchronous cells (Figure S3D). Since asynchronous cultures contain a substantial fraction of G1 cells (Figure S3B) with minimal chromatin-bound CENP-T (Figure 2C), this increased recovery is consistent with a greater proportion of chromatin-bound CENP-T in the G2-arrested population. Thus, CENP-T profiles from asynchronous populations predominantly represent G2 chromatin association, supporting the conclusion that CCAN assembles during G2, potentially late G2, to establish the foundation of functional kinetochore complexes required for chromosome segregation in mitosis.

### Promoter activity driving CCAN components shapes centromeric profiles in *B. mori*

To determine whether CCAN chromatin accumulation during G2 correlates with changes in gene expression, we performed bulk mRNA-seq on FACS-sorted *B. mori* cell populations in G1 and G2 phases. Several CCAN components, including CENP-T, CENP-L and CENP-O, were significantly upregulated in G2, with CENP-T showing the strongest increase among all kinetochore components. In contrast, transcript levels of outer kinetochore components remained largely unchanged (Figure 3D). These results suggest that transcriptional regulation contributes to the accumulation of specific CCAN proteins during G2, whereas recruitment of other kinetochore components may be controlled through post-translational mechanisms.

Given the pronounced G2-specific upregulation of CENP-T, we tested whether transcriptional control of CCAN components contributes to the establishment of centromeric chromatin profiles. Specifically, we ectopically expressed a FLAG-tagged-CENP-T fusion protein under a strong constitutively active promoter (OplE2) and mapped genome-wide binding profiles. This revealed a pronounced anti-correlation with the endogenous CENP-T profiles (Figure 3A and C). This observation could be explained by the preferential and recurrent binding of ectopic CENP-T to accessible, euchromatic regions across the genome, whereas endogenous CENP-T accumulates only during G2 and remains stably bound in transcriptionally inactive regions of the genome.

### CENP-T promoter–driven *C. elegans* CENP-A incorporates into *B. mori* centromeres

If transcriptional control is an important determinant in shaping centromere profiles, we wondered whether a non-native kinetochore protein can be targeted to *B. mori* centromeres. Given the loss of CENP-A and its dedicated loading machinery in Lepidoptera, expression of CENP-A from a heterologous system would provide an ideal scenario to test the role of transcriptional regulation in determining its localization. To this end, we turned to CENP-A of *C. elegans*, another holocentric species whose inner kinetochore architecture differs markedly from that of *B. mori*.

While *C. elegans* only relies on CENP-A^HCP-3^ and CENP-C^HCP-4^, both of which have been lost in Lepidoptera, *B. mori* assembles inner kinetochores using a CCAN-based architecture (Figure 4A). Despite these differences, centromere organization is remarkably similar in both species: centromeric domains preferentially occupy transcriptionally inactive regions and approximately half of the genome is compatible with centromere formation in both organisms ^45^. Nevertheless, centromeric domains are generally larger in *B. mori*, with domains exceeding 20 kb not present in *C. elegans* (Figure 4A and B). These observations suggest that common principles govern centromere positioning across these holocentric species, while species-specific chromatin organization determines domain size. The coexistence of similar centromere organization with fundamentally different inner kinetochore architectures will also enable us to test how a centromere-specifying factor from one holocentric species behaves in another.

**Figure 4.**
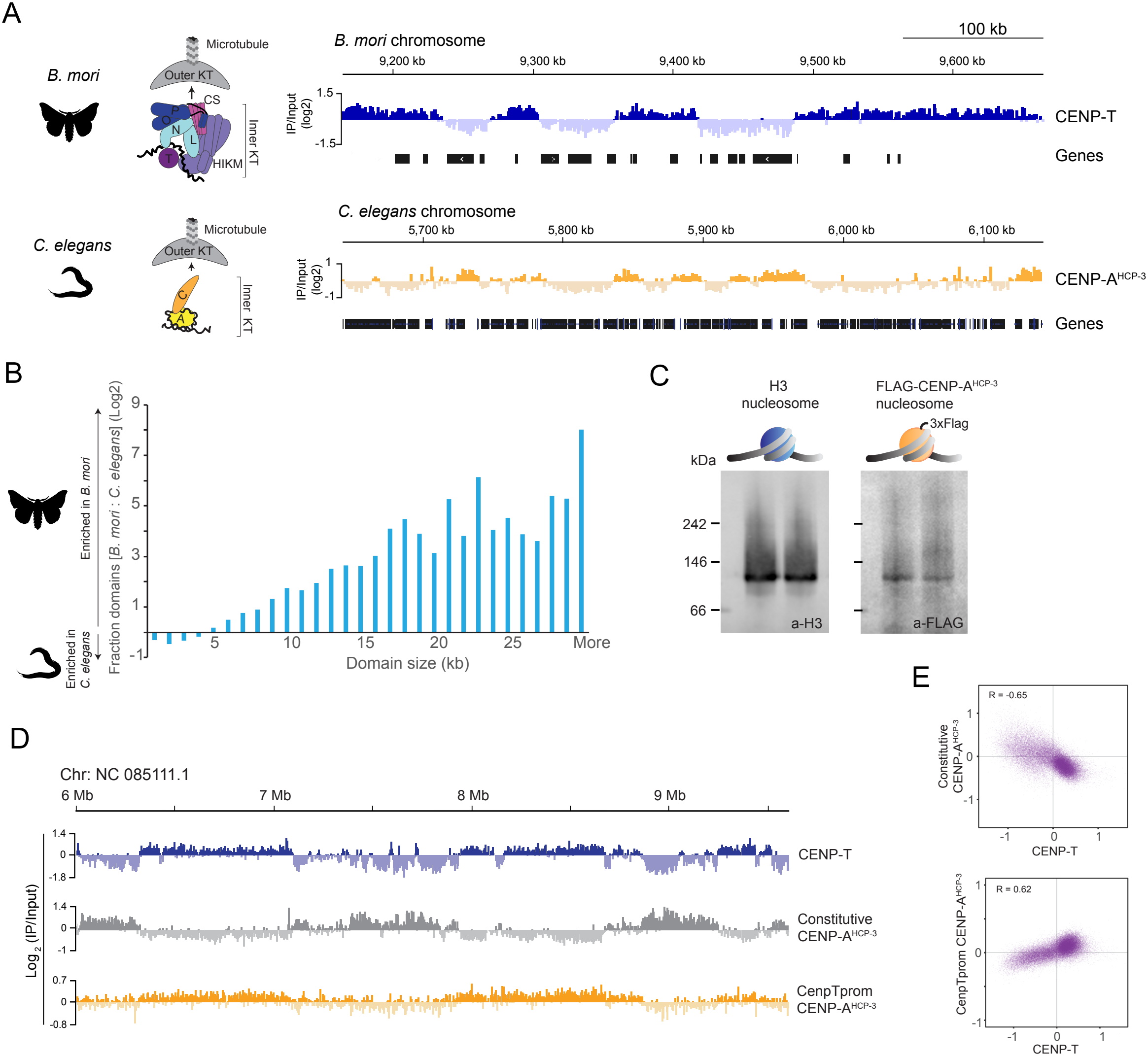
CENP-T expression mimicking *C. elegans* CENP-A incorporates into *B. mori* centromeres. **(A)** Schematic illustrations of *B. mori* (top) and *C. elegans* (bottom) kinetochores, each paired with the corresponding log_2_(IP/Input) ratios of ChIP-seq depicting centromeric regions, CENP-T for *B. mori* and CENP-A^HCP-3^ for *C. elegans* ^45^. Below each centromeric track, a gene annotation track for the respective organism. **(B)** Bar plot of the enrichment ratio of centromeric domain sizes between *B. mori* and *C. elegans* across genomic bins sizes. Positive values indicate relative enrichment in *B. mori*; negative values indicate relative enrichment in *C. elegans.* **(C)** Blue native PAGE Western blot against H3 and ectopically expressed CENP-A^HCP-3^-3xFLAG, showing incorporation of CENP-A^HCP-3^ into *B. mori* nucleosomes. **(D)** Representative 4 Mb genomic window of *B. mori* chromosome NC_085111.1 (1 kb bins) showing: log_2_(IP/Input) ratios for CENP-T ChIP-Seq, and ChIP-Seq of ectopically overexpressed CENP-A^HCP-3^-3xFLAG (OplE2prom::CENP-A^HCP-3^-3xFLAG) labelled as constitutive and CENP-A^HCP-3^-3xFLAG expressed under the endogenous CENP-T promoter (CenpTprom::CENP-A^HCP-3^-3xFLAG). (E) Genome-wide scatterplots (10 kb windows) correlating endogenous CENP-T occupancy and occupancy of overexpressed OplE2prom::CENP-A^HCP-3^-3xFLAG or endogenous CenpTprom::CENP-A^HCP-3^-3xFLAG. Pearson correlation coefficients (R) are indicated.

We therefore expressed FLAG-tagged CENP-A^HCP-3^ in *B. mori* under either a constitutively active promoter (OplE2) or the endogenous CENP-T promoter, defined as the 10 kb region upstream of the CENP-T start codon. To confirm that FLAG-CENP-A^HCP-3^ is incorporated into chromatin, we isolated native nucleosomes and probed for the FLAG epitope. This revealed a clear signal at the expected nucleosome-size position, indicating that CENP-A^HCP-3^ assembles into nucleosomes in *B. mori* cells (Figure 4C) despite the lack of CENP-A^HCP-3^ targeting factors in the *B. mori* genome ^61,62^. We profiled the genomic localization of FLAG-CENP-A^HCP-3^ when expressed from the two different promoters. When driven by the constitutively active OplE2 promoter, CENP-A^HCP-3^ exhibited a strong anti-correlation with endogenous centromeric sites and instead displayed a binding profile resembling that of constitutively expressed CENP-T. In contrast, CENP-A^HCP-3^ expressed under the endogenous CENP-T promoter showed a strong positive correlation with endogenous CENP-T ChIP-seq profiles (Figure 4D and E). These findings support a central role for promoter activity in shaping centromeric profiles in *B. mori*. Remarkably, expression of an evolutionarily distant centromere-specifying protein under the control of the CENP-T promoter was sufficient to recapitulate endogenous centromeric binding patterns.

## Discussion

In this study, we investigate how centromere identity is established and maintained in the holocentric insect *B. mori*. We show that, unlike in monocentric organisms, centromere locations are not fixed but vary between cell types, with changes in gene expression associated with local depletion of centromeric domains. We further demonstrate that the CCAN is not constitutively associated with chromatin but reassembles during the G2 phase. Finally, we uncover that promoter activity driving CCAN components shapes centromere profiles, and demonstrate that this principle is sufficient to target the heterologous *C. elegans* CENP-A^HCP-3^ to endogenous *B. mori* centromere domains.

Our findings support a model in which *B. mori* centromeres lack long-term positional memory. Whereas vertebrate centromeric chromatin is maintained through an epigenetic memory system involving CENP-A-containing nucleosomes that persist at centromeres throughout the cell cycle and guide the re-establishment of centromere identity after cell division, *B. mori* shows variation in centromere location between cell types and loss of chromatin-associated CCAN components during G1. These observations argue against a stable chromatin-bound mark that specifies centromere identity. Instead, centromere position and kinetochore assembly are re-established after each mitosis. This aligns with previous findings suggesting that centromere locations in Lepidoptera are not memorized but passively formed by permissive chromatin state.

The quantification of kinetochore proteins across the cell cycle raises an important question: to what extent are kinetochore proteins turned over during each cell cycle? The absence of detectable chromatin-bound and cytoplasmic signals in G1 suggests a profound reorganization of the kinetochore but does not clarify whether all components are degraded or whether only a subset of key factors is lost. One possibility is that CCAN components required for kinetochore assembly or stability, such as CENP-T or the CENP-HIKM complex, are selectively turned over or displaced, leading to the dissociation of additional CCAN proteins from chromatin. Future studies should investigate the mechanisms of CCAN disassembly in *B. mori*, particularly whether chromatin-associated CCAN components are regulated by post-translational modifications, such as SUMOylation, followed by extraction through the p97/VCP segregase pathway, analogous to mechanisms described for human CENP-A and other CCAN components ^63–65^.

Our findings on kinetochore dynamics in *B. mori* reveal parallels to those in the holocentric nematode *C. elegans*. Despite relying on fundamentally different inner kinetochore architectures, both organisms exhibit highly dynamic centromere organization. In *C. elegans*, CENP-A^HCP-3^ turns over each cell cycle ^45^ and CENP-C^HCP-4^ is restricted to chromatin during mitosis ^66^. In *B. mori* the CCAN is absent from chromatin during G1 and reassembles during G2. Together with the association of centromere domains with low transcriptional activity, these observations suggest that holocentric centromeres in these organisms may be specified through the interplay between a permissive chromatin environment and the cell-cycle-regulated availability of centromere factors. Consistent with this idea, altering CENP-T expression dynamics changes its genomic distribution in *B. mori*. Distinguishing the effects of expression timing versus expression levels will further clarify how transcription regulates centromere profiles in this system. Furthermore, it will also be interesting to determine whether similar mechanisms regulating CENP-A^HCP-3^ expression also contributes to centromere positioning in *C. elegans*.

Remarkably, *C. elegans* CENP-A^HCP-3^ also localized to endogenous *B. mori* centromere domains when expressed under the *B. mori* CENP-T promoter. We consider it unlikely that the *C. elegans* CENP-A functionally engages with the *B. mori* CCAN or contributes to the chromosome segregation process, given the high sequence divergence of kinetochore components and the loss of CENP-A/CENP-C pathway in Lepidoptera. Nevertheless, this observation opens new opportunities to experimentally dissect the shared principles underlying holocentric centromere specification and to test the evolutionary interchangeability of centromere components between divergent holocentric lineages.

Overall, our findings suggest that holocentric Lepidoptera may employ a fundamentally different strategy for chromosome segregation than that found in most monocentric organisms including vertebrates (Figure 5). Rather than preserving a specialized centromere, often located at highly repetitive DNA elements, throughout the cell cycle, *B. mori* appears to repeatedly assemble centromeres and kinetochores when they are required for mitosis. In this regard, centromere specification in Lepidoptera may represent a conceptually simpler solution, reducing the need for a dedicated centromeric locus and the extensive inheritance mechanism required to maintain it.

**Figure 5:**
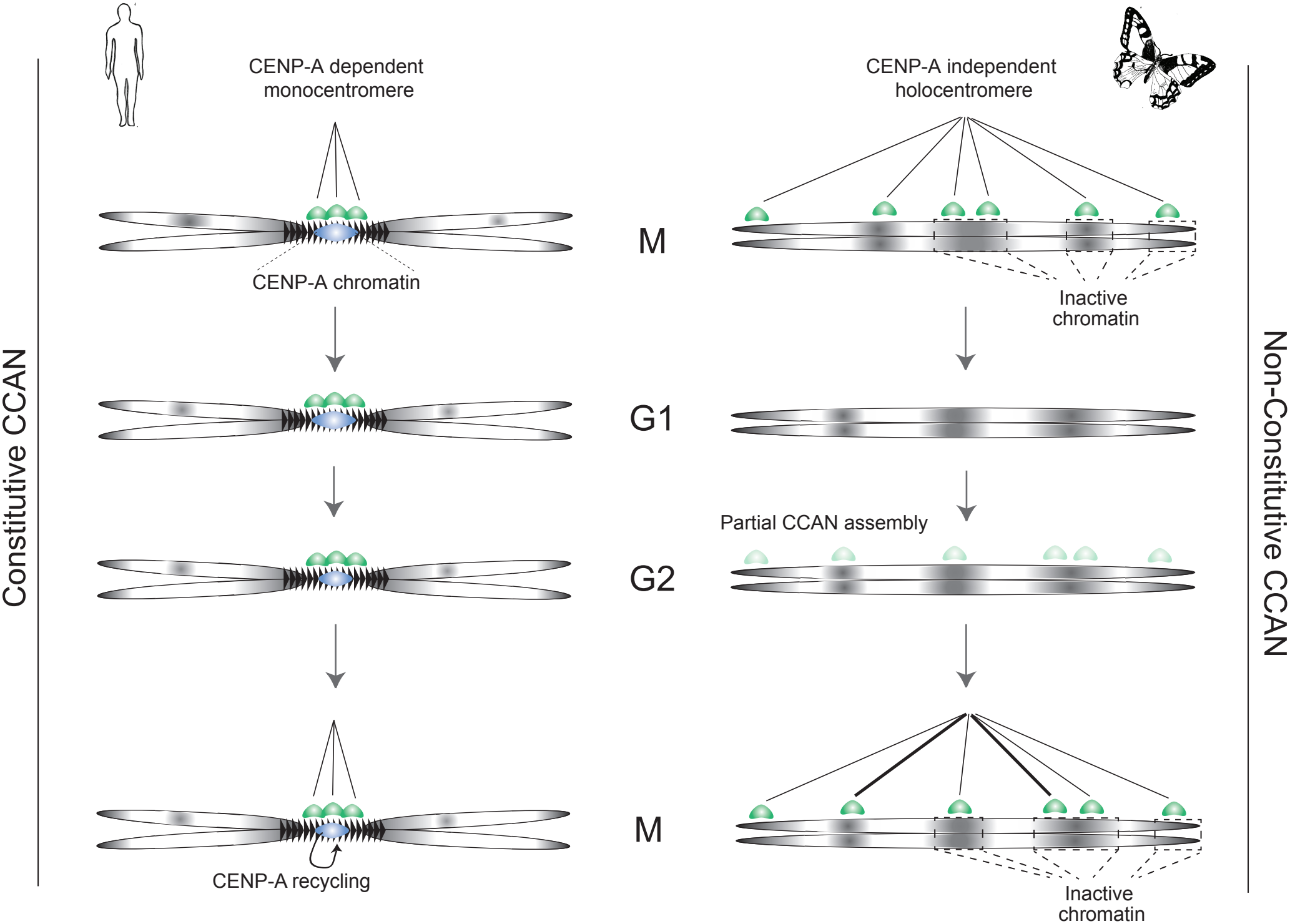
Model comparing centromere and kinetochore dynamics in humans versus *B. mori*.

## Figure legends

**Figure S1**. CENP-T occupancy and mRNA expression from various *B. mori* cell lines

**(A)** Box plots of CENP-T ChIP-seq enrichment (log_2_(IP/Input) ratios) over active genes, inactive genes, and all genes, shown for five *B. mori* cell lines (BmN4, Aff3, M1, Oyanagi2, and Pndw) **(B)** Heatmap correlation matrix of TPM values from bulk RNA-seq of the asynchronous cell lines Aff3, M1, Oyanagi2, Pndw, and three BmN4 replicates. **(C)** Heatmap of genome-wide CENP-T ChIP-seq correlation (10-kb bins) between the cell lines Aff3, M1, Oyanagi2, pndw, and BmN4 (two biological replicates). Pearson correlation coefficients (R) are indicated.

**Figure S2.** Kinetochore localization in mitosis and interphase

**(A)** Representative immunofluorescence images of mitotic *B. mori* chromosomes at four stages (prophase, metaphase, anaphase, telophase) stained with DAPI and immunostained for CENP-T (merge at bottom; DAPI, blue; CENP-T, red). Scale bar, 10 μm. Right, box plots of quantified immunofluorescence signal intensity across the four mitotic stages. Statistical significance was assessed by ordinary one-way ANOVA (α = 0.05). **(B–F)** Same as (A), for CENP-HIKM (B), CS (C), CENP-OP (D), Dsn1 (E), and Spc24/25 (F). **(G)** Representative immunofluorescence images of *B. mori* cells in prophase and interphase, stained with DAPI and immunostained for CENP-T following chromatin extraction with 0.1% Triton X-100 during PFA fixation. **(H)** Same as (G), using a higher Triton X-100 concentration (0.2%).

**Figure S3**. Repli-Seq experiments in BmN4 cells

**(A)** Representative immunofluorescence images of asynchronous BmN4 cells left untreated (Neg Control, top) or treated with 200 µM BrdU for 2 hours (bottom), stained for DNA (left), BrdU incorporation (middle), and merged (right; DNA, blue; BrdU, red). Nuclei are outlined with yellow dotted lines. Scale bar, 10 µm. **(B)** Schematic of the workflow used to sort BmN4 cells into early- and late-S-phase populations for RepliSeq: cells were pulsed with 200 µM BrdU for 2 hours, fixed in ethanol, and stained with propidium iodide; early- and late-replicating populations were then isolated by FACS based on PI profile. **(C)** Heatmap of genome-wide correlation (10 kb bins) between endogenous CENP-T occupancy (BmN4 asynchronous cells) and RepliSeq signal from two biological replicates (Rep 2 and Rep 3). Pearson correlation coefficients (R) are indicated. **(D)** Bar plot of CENP-T-bound DNA quantified by chromatin pull-down from unsynchronized and G2-arrested cells.

## Methods

### Cell Lines and Culture Conditions

*Bombyx mori* ovary-derived cell lines, BmN4-SID1 (systemic RNA interference-deficient 1; RRID:CVCL_Z091) ^67^, were maintained in Sf-900TM II SFM medium (GIBCO 10902-088) supplemented with 10% FBS (fetal bovine serum; Sigma-Aldrich A7030), antibiotic-antimycotic (GIBCO 15240-062), and 2 mM L-glutamine (GIBCO 25030-024) at 27 °C. Aff3 (RRID:CVCL_Z559;^53^), Oyanagi2 [RRID:CVCL_Z564/^55^] and M1 [CVCL_ZF34/^54^] cells were maintained in complete IPL-41 medium ([GIBCO 11405081]; supplemented with 10% FBS (Sigma-Aldrich A7030) at 27 °C. pndw1 cells [NARO-Bm-pndw1-83 ^68^] were maintained in Grace’s Insect Medium (GIBCO, 11590396), supplemented with 10% FBS (Sigma-Aldrich A7030) at 27 °C.

### Construction of expression plasmids

To generated the expression construct driving CENP-A^HCP-3^ under the constitutively active OplE2 promoter 3xFLAG N-terminally tagged CENP-A^HCP-3^ cDNA was cloned into the pHyg plasmid vector^51^ using Gibson Assembly and the following custom primers: CTCGAGTCTAGAGGGCCC, GGATCCGAGCTCGGTACC, TTGGTACCGAGCTCGGATCCA-TGGACTATAAAGACCATGACG, and GCGGGCCCT-CTAGACTCGAGTCAGAGATGTCGAAGGCAG.

To generate the expression construct driving CENP-A^HCP-3^ under the CENP-T promoter 3xFLAG N-terminally tagged CENP-A^HCP-3^ cDNA was cloned into the pHyg plasmid vector ^51^ using Gibson Assembly with the following custom primers: CTCGAGTCTAGAGGGCCC, GGATCCGAGCTCGGTACC, TTGGTACCGAGCTCGGATCCA-TGGACTATAAAGACCATGACG, and GCGGGCCCTCTAGACTCGAGTCAGAGATGTCGAAGGCAG. The CENP-T promoter was amplified as a 5 kb region upstream of the CENP-T start codon (ATG) from genomic DNA extracted from adult *B. mori* heads, using the primers GCACGTGCATTTGGCAGTTC, TGTTGCTTTTATTAAACTCTACAAAAGAAAATGTAAC.

To generated the expression construct driving *B. mori* CENP-T under the OplE2 promoter, 3xFLAG N-terminally tagged CENP-T cDNA was cloned into the pHyg plasmid vector ^51^ using Gibson Assembly with the following custom primers: CTCGAGTCTAGAGGGCCC, GGATCCGAGCTCGGTACC, TTGGTACCGAGCTCGGATCCATGGACT-ATAAAGACCATGACG, and GCGGGCCCT-CTAGACTCGAGTCAGAGATGTCGAAGGCAG.

### Construction of a stable cell line

Between 2 and 4 µg of plasmid DNA was transfected into BmN4-Sid1 cells (RRID: CVCL_Z091) at 0.8 × 10 cells/ml using X-tremeGENE HP (Roche, cat. no. 6366236001), following the manufacturer’s instructions. For immunofluorescence (IF) experiments, cells were grown on coverslips sterilized in 100% ethanol before transfection. Stable cell lines were selected using 250 μg/mL Hygromycin B (Roche, catalog #10843555001) until no viable cells remained in the control population. Expression of the construct was confirmed by immunofluorescence.

### RNAi-mediated knock-down and cell cycle analysis

BmN4-SID1 cells were incubated with 100 μg/ml double-stranded RNA (dsRNA) targeting endogenous *B. mori* Cdk1 mRNA (NM_001044047) for five days to arrest cells in G2. For FACS, cells were harvested and fixed in 70% ethanol overnight at 4 °C. Fixed cells were centrifugated at 600g for 5 minutes and washed once with PBS at room temperature and resuspended in 500 μl PBS containing propidium iodide (PI, 0.125 μg/ml) and RNase A (2.5 μg/ml). Samples were incubated for 30 min at 37 °C and filtered through a cell strainer cap into 5 ml round-bottom FACS tubes to remove clumps. Cell cycle profiles were acquired on an Attune NxT flow cytometer (Thermo Fisher Scientific) with a 488 nm laser. Cells were gated on FSC-A versus SSC-A to exclude debris, and singlets were identified on PI-area versus PI-width plots. Cell cycle distribution was visualized as a histogram of PI area. For CENP-T ChIP-seq in G2-arrested cells, BmN4-SID1 cells were grown in two 75 cm² tissue culture flasks (Corning, cat. no. 353136) and treated with 100 μg/ml *Cdk1* dsRNA for five days, as above, arrest efficiency was confirmed by PI staining. Cells were then processed for X-ChIP-seq as described in (X-ChIP-seq using in-house protocol), and CENP-T enrichment tracks were generated.

### Sorting of G1 and G2 interphasic stages

Cells were diluted into flow cytometry tubes containing 1 ml of cell suspension in complete medium at a concentration of 1 × 10^6^ cells/ml. Vybrant DyeCycle Green stain (Thermo Fisher Scientific, catalog # V35004) was added at 2 μl per tube. Cells were incubated at 37 °C for 30 minutes protected from the light with gentle shaking at 250 rpm. Sorting was performed on a SH800S Cell Sorter (Sony Biotechnology) using 488 nm excitation and green emission filters. Cells were sorted directly into complete medium and immediately cytospun onto coverslips, then fixed using either 4% paraformaldehyde (PFA) or ice-cold acetone. Immunofluorescence staining was subsequently performed, and cells were imaged using either the Thunder widefield microscope or the Zeiss LSM780 confocal microscope. For G1 and G2 mRNA expression analyses sorting was performed using the Sorter Cytoflex SRT and similar gating strategies. Sorting was performed into 150 μl of TRIzol reagent (Invitrogen, catalog #15596026) to avoid RNA degradation (Figure 3).

### Immunofluorescence

Cells were fixed either in 100% ice-cold acetone for staining with Spc24/25 and Dsn1 antibodies or in 4% paraformaldehyde (PFA) for staining with CENP-T, CS, CENP-HIKM and CENP-OP antibodies. Following fixation, cells were permeabilized with 0.3% Triton X-100 in PBS (PBS-T) and subsequently blocked in 3% bovine serum albumin (BSA) in PBS-T, filtered through a 0.2 μm membrane. Primary antibody incubations were performed overnight at 4 °C in blocking buffer. The following primary antibodies were used at a 1:1000 dilution: anti-CENP-T serum (rabbit polyclonal), anti-Dsn1 serum (rabbit polyclonal), anti-CENP-OP serum (rabbit polyclonal), Spc24/25 serum (rabbit polyclonal), anti-CENP-HIKM serum (guinea pig polyclonal) and anti-CS (mouse polyclonal); all antibodies were generated by Covalab (Villeurbanne, France). The next day, cells were washed three times with PBS-T and incubated for 1 hour at 4 °C with secondary antibodies diluted 1:1000 blocking buffer. The following fluorescent-conjugated secondary antibodies were used: Donkey anti-Mouse IgG (H+L) Alexa Fluor 647, Highly Cross-Adsorbed (Thermo Fisher Scientific, catalog # A-31571, RRID: AB_162542); Goat anti-Guinea 594 IgG (H+L), Highly Cross-Adsorbed (Thermo Fisher Scientific, catalog # A-11076, RRID:AB_2534120); Alexa Fluor 594 Goat anti-Rabbit IgG Alexa Fluor 568 (Thermo Fisher Scientific, catalog # A-11011, RRID: AB_143157); Goat anti-Mouse IgG Alexa Fluor 568 (Thermo Fisher Scientific, catalog #A-11004, RRID: AB_2534072); and Goat anti-Rabbit IgG (H+L) Alexa Fluor 647, Highly Cross-Adsorbed (Thermo Fisher Scientific, catalog # A-21245 RRID: AB_2535813). After secondary incubation, cells were washed three times with PBS-T, counterstained with DAPI (Sigma, catalog # D9542) for 5 min at room temperature, washed again in PBS-T, and mounted in Vectashield Antifade Mounting Medium (Vector Laboratories, catalog # H-1000; RRID: AB_2336789).

### Microscopy

Mitotic and interphase BmN4-SID1 cells were imaged on a Leica THUNDER Imager (inverted widefield) with 63× and 100× oil immersion objectives (NA 1,4). Z-stacks were acquired at 0.1–0.2 μm steps and processed with Large Volume Computational Clearing (LVCC) in Leica Application Suite X (RRID:SCR_013673). Fluorescence intensity was quantified in Fiji ^69^ on max-projected, LVCC-processed images. For interphase cells, 30 nuclei per condition were manually segmented using the DAPI signal. The mean fluorescence intensity of each nucleus was corrected by subtracting the mean signal of three 30 pixels in diameter ROIs placed in the cytoplasm. Mitotic cells were analyzed in the same way, with at least 20 cells per mitotic stage (prophase, metaphase, anaphase and telophase). The mean intensity was measured over the DAPI-defined chromosome area.

For Triton X-100 pre-extraction experiments, cells were imaged on a Zeiss LSM780 confocal microscope using 405, 488 and 561 nm laser lines and a 63× Plan-Apochromat oil immersion objective (NA 1.4) with 2.5× digital zoom. Sequential scanning was performed at 512 × 512 pixels (pixel size ∼0.105 μm), with a pinhole of 1 Airy unit and a z-step of 0.34 μm. Images were acquired at 16-bit depth with 4-line averaging and a scan speed of 10.

### **X-**ChIP-seq using in-house protocol

Cross-linked chromatin immunoprecipitation followed by next-generation sequencing (X-ChIP-seq) was performed as described in ^70^, with the following modifications. Two confluent T75 flasks (Thermo Fisher Scientific, cat. no. 156499) of Aff3, Oyanagi2, M1, pndw, and BmN4-Sid1 cells (used for anti-CENP-T, anti-H3K27me3, anti-H3K36me3, and anti-3xFLAG X-ChIP-seq) were used. Cells were cross-linked in freshly prepared 1% methanol-free formaldehyde (Thermo Fisher Scientific, catalog # 28906) for 10 min at room temperature. Cross-linking was quenched by adding glycine to a final concentration of 125 mM and incubating for 2 min at room temperature. Cells were washed with ice-cold PBS and incubated for 10 min in 150 μl ice-cold lysis buffer (1% SDS, 10 mM EDTA, 50 mM Tris-HCl pH 8.1) supplemented with cOmplete Protease Inhibitor Cocktail (Roche, catalog # 11697498001). To the lysates, 1350 μl ChIP buffer (1% Triton X-100, 150 mM NaCl, 2 mM EDTA, 20 mM Tris-HCl pH 8.1) supplemented with protease inhibitors was added, followed by 4.5 μl of 1 M CaCl2 (3 mM final concentration). Samples were pre-warmed for 2 min at 37 °C, then nuclei were digested with 10 units of MNase (Sigma, catalog # N3755-500UN) for 15 min at 37 °C. The MNase reaction was stopped by adding 30 μl of 0.5 M EDTA and 60 μl of 0.5 M EGTA. Each MNase-treated nuclei sample was then sonicated using a Covaris E220 sonicator under the following parameters: 150 sec, 10% duty cycle, 75 W peak incident power, 200 cycles/burst, at 7 °C. Sonicated chromatin was centrifuged at 16,000 g for 3 min, and the clear supernatant containing solubilized chromatin was collected as either input or immunoprecipitated (IP) chromatin. Antibody serum was diluted in 0.02% Tween-20 and incubated with Protein A Dynabeads (Thermo Fisher Scientific, catalog # 10001D) for 10 min at room temperature to allow antibody-bead binding. The beads were washed with ChIP buffer and mixed with IP chromatin. Alternatively, for FLAG ChIP, anti-FLAG M2 antibody-conjugated beads (Sigma, catalog # M8823; RRID: AB_2637089) were added directly to input chromatin. All samples were incubated overnight at 4 °C. The next day, chromatin-bound beads were collected on a magnetic rack and washed with the following ice-cold buffers: once with low-salt TSE I (0.1% SDS, 1% Triton X-100, 150 mM NaCl, 2 mM EDTA, 20 mM Tris-HCl pH 8.1); four times with high-salt TSE II (0.1% SDS, 1% Triton X-100, 500 mM NaCl, 2 mM EDTA, 20 mM Tris-HCl pH 8.1); and three times with 1× TE (10 mM Tris-HCl pH 8.0, 1 mM EDTA). DNA was extracted directly from chromatin-bound beads or input samples by adding DNA extraction buffer (20 mM Tris-HCl pH 8.1, 10 mM EDTA, 5 mM EGTA, 300 mM NaCl, 1% SDS), incubating at 37 °C, and reversing cross-links by adding proteinase K (Qiagen, catalog # 5319131) followed by overnight incubation at 65 °C. DNA was purified by phenol:chloroform extraction and precipitated with sodium acetate and 100% ethanol in the presence of glycogen. Purified DNA was resuspended in 1× TE containing RNase (1 μg/μl) and incubated for 15 min at 37 °C. Nucleosome profiles for input and ChIP DNA were analyzed on an Agilent 4200 Tapestation using the DNA High Sensitivity kit. 8.6 Next-generation sequencing and ChIP-seq data analysis. All steps of Illumina library preparation were performed according to the manufacturer’s specifications (ref or RRID). PCR amplification was performed with 10–16 cycles, with the number of cycles determined based on DNA concentration following immunoprecipitation (IP).

### Next-generation sequencing and ChIP-seq data analysis

Curie’s in-house pipeline for ChIP-seq analysis was used to align paired end reads to the *B. mori* genome assembly ASM302699v2 ^71^. Default parameters were used throughout the pipeline ^72^, including adapter trimming with TrimGalore! ^73^ and mapping of paired-end Illumina reads using Bowtie2 ^74^. Duplicate reads were removed using Picard tools (http://broadinstitute.github.io/picard/). ChIP-seq signal tracks were generated using the bamCoverage function from deepTools2 ^75^, producing histograms of the average log2 ratio of RPKM (reads per kilobase per million mapped reads)-normalized read counts in IP over Input across genome-wide 10 kb windows. These tracks were visualized using IGV (Integrative Genomics Viewer) ^76^. The multiBigwigSummary function from deepTools2 was used to compute average log2-ratios of RPKM-normalized read counts in IP versus Input for each 10 kb bin, which were then used to generate scatterplots representing correlations between different ChIP-seq targets. Scatterplots and Pearson correlation coefficients (R) were calculated in RStudio, excluding 10 kb windows with zero mapped reads in both IP and Input.

### Genome-wide replication timing profiling (early/late Repli-seq)

Replication timing was profiled by early/late (E/L) Repli-seq, adapted from ^60^ for BmN4-SID1 cells. Cells were labeled for 2 h at 27 °C with 200 μM EdU (Sigma-Aldrich, cat. no. B5002) instead of the 100 μM (BrdU) described in the original protocol. Cells were then harvested from a 75 cm² tissue culture flask (Corning, cat. no. 353136), fixed and stained with propidium iodide as described in the published protocol, and sorted using a BD FACSAria Fusion flow cytometer equipped with a 100 µm nozzle, controlled by BD FACSDiva software version 9.0.1 into early and late S phase fractions according to DNA content. Cells were gated sequentially using FSC-A versus SSC-A (P1), followed by a rectangular gate based on Yel Gr-C-610_20-W versus Yel Gr-C-610_20-A (P2), and fluorescence-intensity gates to isolate early-S and late-S populations. For each fraction, 40,000–45,000 cells were sorted instead of the 20,000 recommended. Nascent DNA was captured by BrdU IP, and libraries were prepared with the KAPA Hyper Prep and IDT for Illumina TruSeq DNA UD Indexes (cat. no. 20021453). High-throughput sequencing was performed by the CurieCoreTech Next Generation Sequencing (ICGex) platform at Institut Curie, Paris, France. Using an Illumina NovaSeq 6000 (S1 flow cell, paired-end 100 bp). Reads were processed as described ^60^ (bowtie2, ASM3026992v2 genome and 1kb bins), replication timing was calculated as log2(early/late) (2 replicates).

### RNA extraction from sorted cohorts for mRNA-seq

Total RNA was isolated from G1 and G2 sorted cohorts derived from 400 μl of BmN4-SID1 culture medium containing at least 50,000 cells per replicate using TRIzol reagent (Invitrogen, catalog # 15596018), following the manufacturer’s instructions. RNA integrity was assessed using the Agilent High Sensitivity RNA ScreenTape Analysis (Agilent, catalog # 5067-5579) on a 4200 TapeStation System (Agilent, catalog # G2991BA). Only samples with an RNA Integrity Number (RIN) of 8.5 or higher were selected for downstream library preparation. Poly(A)-selected RNA-seq libraries were prepared using the Illumina TruSeq Stranded mRNA protocol and sequenced by the CurieCoreTech Next Generation Sequencing (ICGex) platform at Institut Curie, Paris, France. Adapter-trimmed, paired-end reads were mapped to the *Bombyx mori* genome assembly ASM302699v2) using Curie’s in-house pipeline for RNA-seq analysis ^72^.

### Differential expression analysis and volcano plot generation

Differential gene expression analysis between G1 and G2 RNA-seq samples was performed in a Jupyter notebook using the pandas and scanpy Python packages for data handling and preprocessing, followed by the PyDESeq2 package (version 0.4.12) for differential expression analysis. Raw count matrices were filtered and formatted using pandas, and quality control was conducted with scanpy. Differentially expressed genes were identified using the Wald test implemented in PyDESeq2, and significance thresholds were set at an adjusted p-value < 0.05 and absolute log2 fold change > 1. Volcano plots were generated using the EnhancedVolcano package in R via rpy2 or exported data, plotting log2 fold change on the x-axis and −log10 of the adjusted p-value on the y-axis. Significantly upregulated and downregulated genes were highlighted to visualize genome-wide expression changes between G1 and G2 populations.

### Differential CENP-T occupancy at differentially expressed genes between cell lines

Genes differentially expressed between two cell lines were identified from in-house bulk RNA-seq data using transcripts per million (TPM): a gene was considered expressed in one cell line (TPM ≥ 1) and not expressed in the other (TPM < 1). The coordinates of these genes were saved as BED files, one for each direction of change. CENP-T occupancy was taken from log2(IP/Input) bigWig tracks (1 kb resolution, ASM3026992v2 assembly). For each region, the mean signal in a 6 kb window centered on the region (±3 kb, 50 bp bins) was computed with deepTools computeMatrix. The difference in CENP-T occupancy between cell lines (cell line B − cell line A) was calculated per region. As a control, the same calculation was done on 6 kb windows covering the entire genome (bedtools makewindows). Differences were compared with the genome-wide background using two-sided Mann-Whitney U tests and displayed as box plots.

### Centromere domain comparisons between *B. mori* and *C. elegans*

For *B. mori*, in-house CENP-T ChIP-seq data from BmN4-SID1 cells was mapped to the ASM3026992v2 genome assembly, and a log2(IP/Input) track was generated. For *C. elegans*, published CENP-A^HCP-3^ ChIP-seq data (GEO: GSE44412, sample GSM1089264;^46^), mapped to the WS220 genome release using Novoalign, were obtained as a processed BED file. Tracks from both organisms were divided into 1 kb bins. Bins with log2(IP/Input) > 0 were considered positive, and contiguous positive bins were merged into centromeric domains. Domain size was defined as the number of consecutive positive bins. Domains were grouped by size, with each size forming its own group, and the proportion of domains in each group was calculated for each organism and displayed as a bar graph.

## Acknowledgements

We thank Sundar Ram Sankaranarayanan for helpful suggestions on the manuscript and Harmit Malik for title suggestions. We thank Nikolina Sekulic for helpful discussion on native nucleosome preparations. We would also like to thank Life Science Editors for editing services. PL was supported by a PhD Program scholarship (GA No. 847718), IAD receive salary support from the CNRS. This work is supported by the Labex DEEP ANR-11-LABX-0044 part of the IDEX Idex PSL ANR-10-IDEX-0001-02 PSL, an ATIP-AVENIR Research grant, the Fondation pour la Recherche Médicale (FRM)/Fondation Schlumberger (FSER202202015420), Institut Curie, the ERC (CENEVO-758757) and CHROMOGENEVO-101170827 (IAD), this project has received funding from the European Union’s Horizon 2020 research and innovation programme under the Marie Skłodowska-Curie grant agreement No 847718

