## Supplementary figures and images for "*Bombyx mori* builds holocentric centromeres every cell cycle"

### Supplemental Materials

**A**

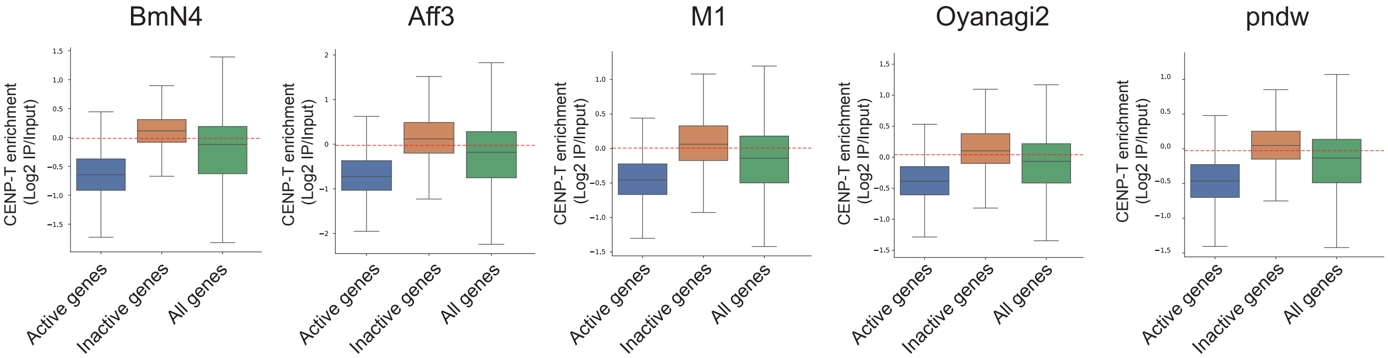

BmN4
CENP-T enrichment (Log2 IP/Input)
1.5
1.0
0.5
0.0
−0.5
−1.0
−1.5
Active genes
Inactive genes
All genes
Aff3
CENP-T enrichment (Log2 IP/Input)
2
1
0
−1
−2
Active genes
Inactive genes
All genes
M1
CENP-T enrichment (Log2 IP/Input)
1.0
0.5
0.0
−0.5
−1.0
−1.5
Active genes
Inactive genes
All genes
Oyanagi2
CENP-T enrichment (Log2 IP/Input)
1.5
1.0
0.5
0.0
−0.5
−1.0
−1.5
Active genes
Inactive genes
All genes
pndw
CENP-T enrichment (Log2 IP/Input)
1.0
0.5
0.0
−0.5
−1.0
−1.5
Active genes
Inactive genes
All genes


**B**

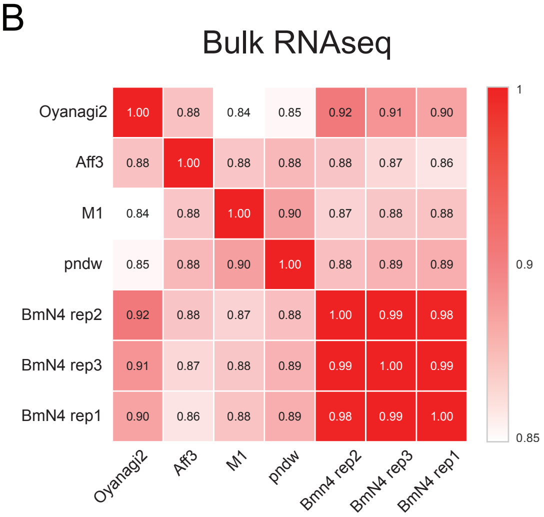

Bulk RNAseq
Oyanagi2 1.00 0.88 0.84 0.85 0.92 0.91 0.90
Aff3 0.88 1.00 0.88 0.88 0.88 0.87 0.86
M1 0.84 0.88 1.00 0.90 0.87 0.88 0.88
pndw 0.85 0.88 0.90 1.00 0.88 0.89 0.89
BmN4 rep2 0.92 0.88 0.87 0.88 1.00 0.99 0.98
BmN4 rep3 0.91 0.87 0.88 0.89 0.99 1.00 0.99
BmN4 rep1 0.90 0.86 0.88 0.89 0.98 0.99 1.00
Oyanagi2
Aff3
M1
pndw
Bmn4 rep2
BmN4 rep3
BmN4 rep1
1
0.9
0.85


**C**

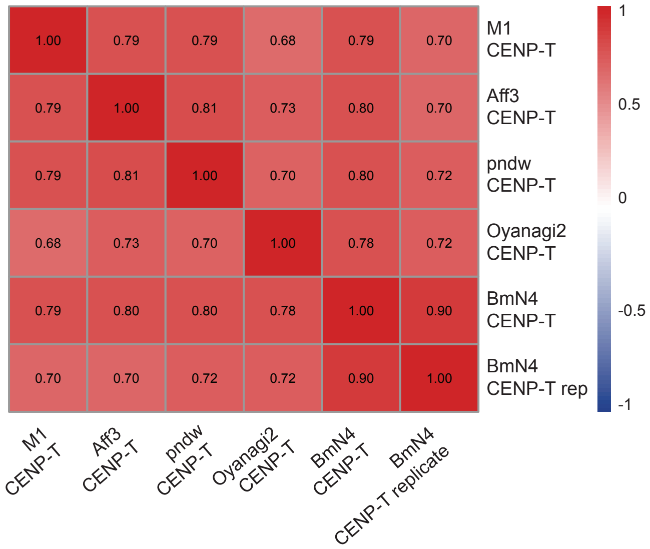

1.00 0.79 0.79 0.68 0.79 0.70 M1 CENP-T
0.79 1.00 0.81 0.73 0.80 0.70 Aff3 CENP-T
0.79 0.81 1.00 0.70 0.80 0.72 pndw CENP-T
0.68 0.73 0.70 1.00 0.78 0.72 Oyanagi2 CENP-T
0.79 0.80 0.80 0.78 1.00 0.90 BmN4 CENP-T
0.70 0.70 0.72 0.72 0.90 1.00 BmN4 CENP-T rep
M1 CENP-T
Aff3 CENP-T
pndw CENP-T
Oyanagi2 CENP-T
BmN4 CENP-T
BmN4 CENP-T replicate
1
0.5
0
-0.5
-1

#### Figure S2

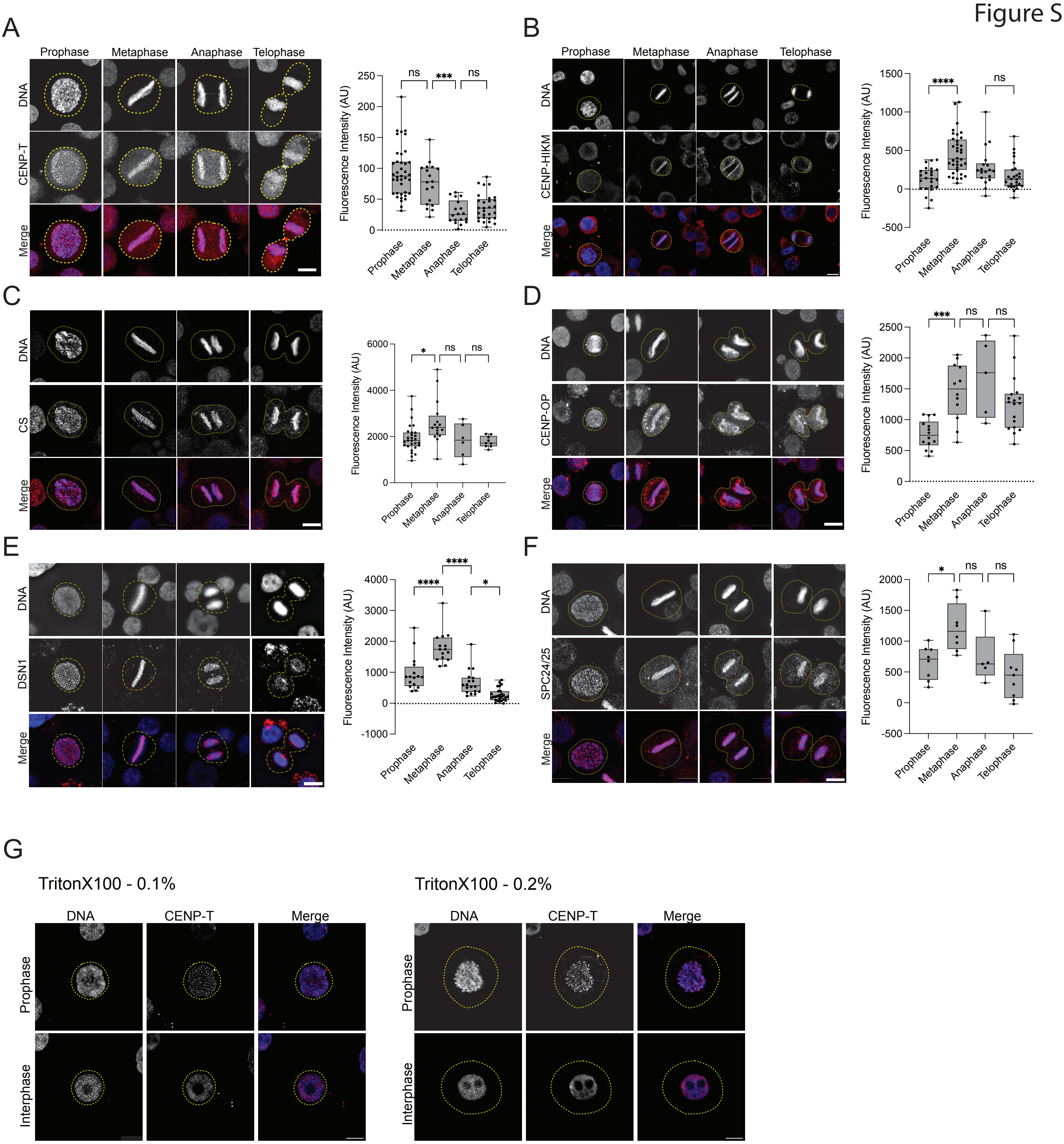


A
Prophase
Metaphase
Anaphase
Telophase
DNA
CENP-T
Merge
Fluorescence Intensity (AU)
250
200
150
100
50
0
ns
***
ns
Prophase
Metaphase
Anaphase
Telophase
B
Prophase
Metaphase
Anaphase
Telophase
DNA
CENP-HIKM
Merge
Fluorescence Intensity (AU)
1500
1000
500
0
-500
****
ns
Prophase
Metaphase
Anaphase
Telophase
C
DNA
CS
Merge
Fluorescence Intensity (AU)
6000
4000
2000
0
*
ns
ns
Prophase
Metaphase
Anaphase
Telophase
D
DNA
CENP-OP
Merge
Fluorescence Intensity (AU)
2500
2000
1500
1000
500
0
***
ns
ns
Prophase
Metaphase
Anaphase
Telophase
E
DNA
DSN1
Merge
Fluorescence Intensity (AU)
4000
3000
2000
1000
0
-1000
****
****
*
Prophase
Metaphase
Anaphase
Telophase
F
DNA
SPC24/25
Merge
Fluorescence Intensity (AU)
2000
1500
1000
500
0
-500
*
ns
ns
Prophase
Metaphase
Anaphase
Telophase
G
TritonX100 - 0.1%
DNA
CENP-T
Merge
Prophase
Interphase
TritonX100 - 0.2%
DNA
CENP-T
Merge
Prophase
Interphase

#### Figure S3

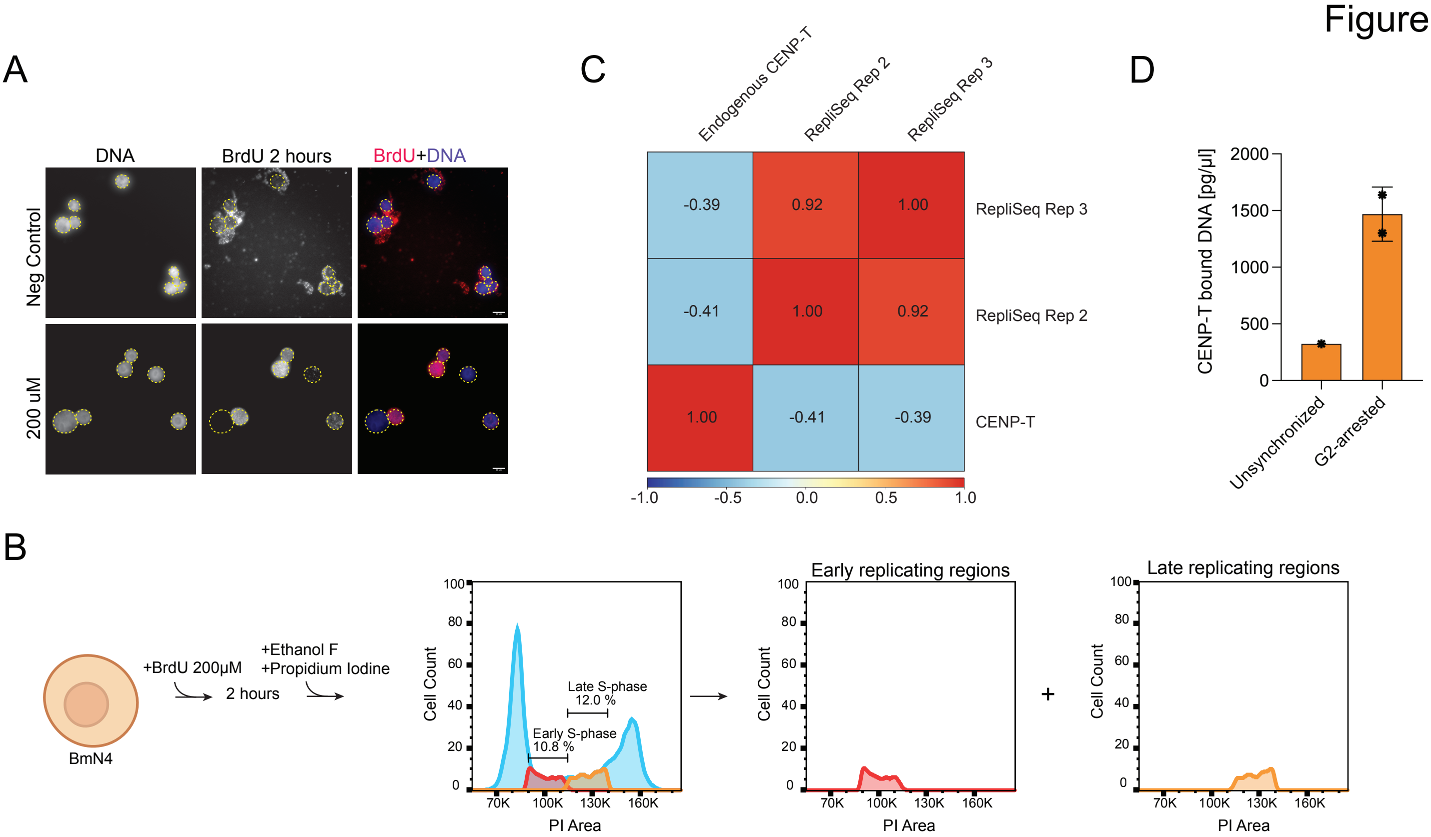

A
DNA
BrdU 2 hours
BrdU+DNA
Neg Control
200 uM
C
Endogenous CENP-T
RepliSeq Rep 2
RepliSeq Rep 3
-0.39 0.92 1.00 RepliSeq Rep 3
-0.41 1.00 0.92 RepliSeq Rep 2
1.00 -0.41 -0.39 CENP-T
-1.0 -0.5 0.0 0.5 1.0
D
CENP-T bound DNA [pg/µl]
2000
1500
1000
500
0
Unsynchronized
G2-arrested
B
BmN4
+BrdU 200µM
2 hours
+Ethanol F
+Propidium Iodine
Cell Count
100
80
60
40
20
0
Late S-phase
12.0 %
Early S-phase
10.8 %
70K 100K 130K 160K
PI Area
Early replicating regions
Cell Count
100
80
60
40
20
0
70K 100K 130K 160K
PI Area
+
Late replicating regions
Cell Count
100
80
60
40
20
0
70K 100K 130K 160K
PI Area
